# Virome mining of public RNA sequencing data uncovers novel tick-borne virus–host associations

**DOI:** 10.64898/2026.12.08.772158

**Authors:** Takeru Tsunoi, Junna Kawasaki, Takeshi Arashiro, Sho Miyamoto, Takashi Kondo, Jumpei Ito, Tadaki Suzuki

## Abstract

Tick-borne viruses (TBVs) pose a significant threat to human and animal health. Characterizing their host range and geographic distribution is important for understanding their transmission dynamics and assessing the risk of emerging infectious diseases. However, the range of animal species potentially involved in TBV maintenance and transmission remains poorly understood. In this study, we screened 140,909 publicly available RNA sequencing (RNA-seq) data derived from ticks, mites, birds, and mammals. This screening yielded 1,202 genus-level viral detections across 13 genera from eight families that include TBVs. Among these detections, we identified 13 previously unreported genus-level virus–host relationships supported by viral sequences covering >20% of the reference viral genome. In particular, four of these relationships involved the genus *Bandavirus*. Nearly complete genomes of severe fever with thrombocytopenia syndrome virus were detected in RNA-seq data derived from two heron species (*Nycticorax nycticorax* and *Egretta garzetta*) and a bat species (*Vespertilio sinensis*) sampled in China. Malsoor virus-related sequences were also detected in RNA-seq data derived from a bat species (*Eonycteris spelaea*) sampled in Singapore. Our findings demonstrate that large-scale reanalysis of publicly available RNA-seq data can reveal previously unreported virus–host relationships and complement conventional surveillance of TBVs.

## Introduction

Ticks transmit viruses among vertebrate hosts through blood-feeding. Pathogenic tick-borne viruses (TBVs) can cause fatal infections in humans, livestock, and wildlife, with potentially substantial public health and economic consequences, underscoring the need for ongoing surveillance (Moming et al. 2024). Because diverse animal species can contribute to the maintenance and amplification of TBVs, comprehensive surveillance encompassing a broad range of host species is essential to understanding their prevalence and transmission from a One Health perspective.

Severe fever with thrombocytopenia syndrome (SFTS) is an emerging tick-borne disease first reported in 2009, with an initial case fatality rate of up to 30% in humans (B. Xu et al. 2011; Yu et al. 2011; Shi et al. 2018). The disease is caused by SFTS virus (SFTSV), a member of the genus *Bandavirus* (family *Phenuiviridae*). SFTSV is widely distributed across East Asia, with distinct phylogenetic lineages occurring in different regions (Sang et al. 2024). The virus is primarily transmitted by the hard tick *Haemaphysalis longicornis*, which parasitizes diverse vertebrate species. Previous studies have reported evidence of SFTSV infection in various mammals and birds (A.-L. Xu et al. 2024; Z. Li et al. 2016; Byun et al. 2025). In addition, migratory birds can carry SFTSV-infected ticks, potentially contributing to the geographic spread of the virus (Yun et al. 2015; Ji et al. 2024). These findings highlight the need to investigate a broad range of animal species to better understand their roles in the maintenance and geographic spread of TBVs.

Recent advances in sequencing technologies have led to the rapid accumulation of large volumes of publicly available data, including RNA sequencing (RNA-seq) data. Because RNA-seq can capture viral RNA sequences alongside host transcripts, reanalysis of these data can reveal previously unrecognized viral infections. Previous studies have conducted large-scale screening for viral sequences in publicly available RNA-seq data, including those derived from avian and mammalian species (Kawasaki et al. 2021; Edgar et al. 2022; Wang et al. 2025). Although similar approaches have been used to characterize viral diversity in ticks (Lin and Pascall 2024; Ergunay et al. 2025), few studies have systematically screened for TBV-related sequences in publicly available data from both ticks and vertebrate hosts.

In this study, we analyzed more than 140,000 publicly available RNA-seq data derived from ticks, mites, birds, and mammals, resulting in 1,202 genus-level detections of TBV-related viruses. Based on these detections, we identified several previously unreported virus–host relationships, including those involving viruses known to be pathogenic to humans. Our findings demonstrate the utility of large-scale reanalysis of publicly available RNA-seq data for expanding our understanding of the host ranges and geographic distributions of TBVs.

## Materials and Methods

### Collection of publicly available RNA-seq data

Accession numbers of RNA-seq data derived from Acari, Aves, and Boreoeutheria were retrieved from the National Center for Biotechnology Information (NCBI) Sequence Read Archive (SRA; https://www.ncbi.nlm.nih.gov/sra) using the following taxon-specific search queries: (“Acari”[Organism] OR “Acari”[All Fields]) AND (“biomol rna”[Properties] AND “library layout paired”[Properties] AND “filetype fastq”[Properties]), (“Aves”[Organism] OR “Aves”[All Fields]) AND (“biomol rna”[Properties] AND “library layout paired”[Properties] AND “filetype fastq”[Properties]), and (“Boreoeutheria”[Organism] OR “Boreoeutheria”[All Fields]) AND (“biomol rna”[Properties] AND “library layout paired”[Properties] AND “filetype fastq”[Properties]) NOT (“Homo sapiens”[Organism]) NOT (“Mus musculus”[Organism]). Of the SRA data released between January 2010 and October 2024, 140,909 (Acari, 5,277; Aves, 19,362; Boreoeutheria, 116,270) had corresponding contigs available in Logan (Chikhi et al. 2025) and were included in subsequent analyses (**Fig. 1A and Supplementary Table 1**). The contig files were downloaded from the Logan repository hosted on Amazon S3 (https://s3.amazonaws.com/logan-pub/c/).

**Figure 1.**
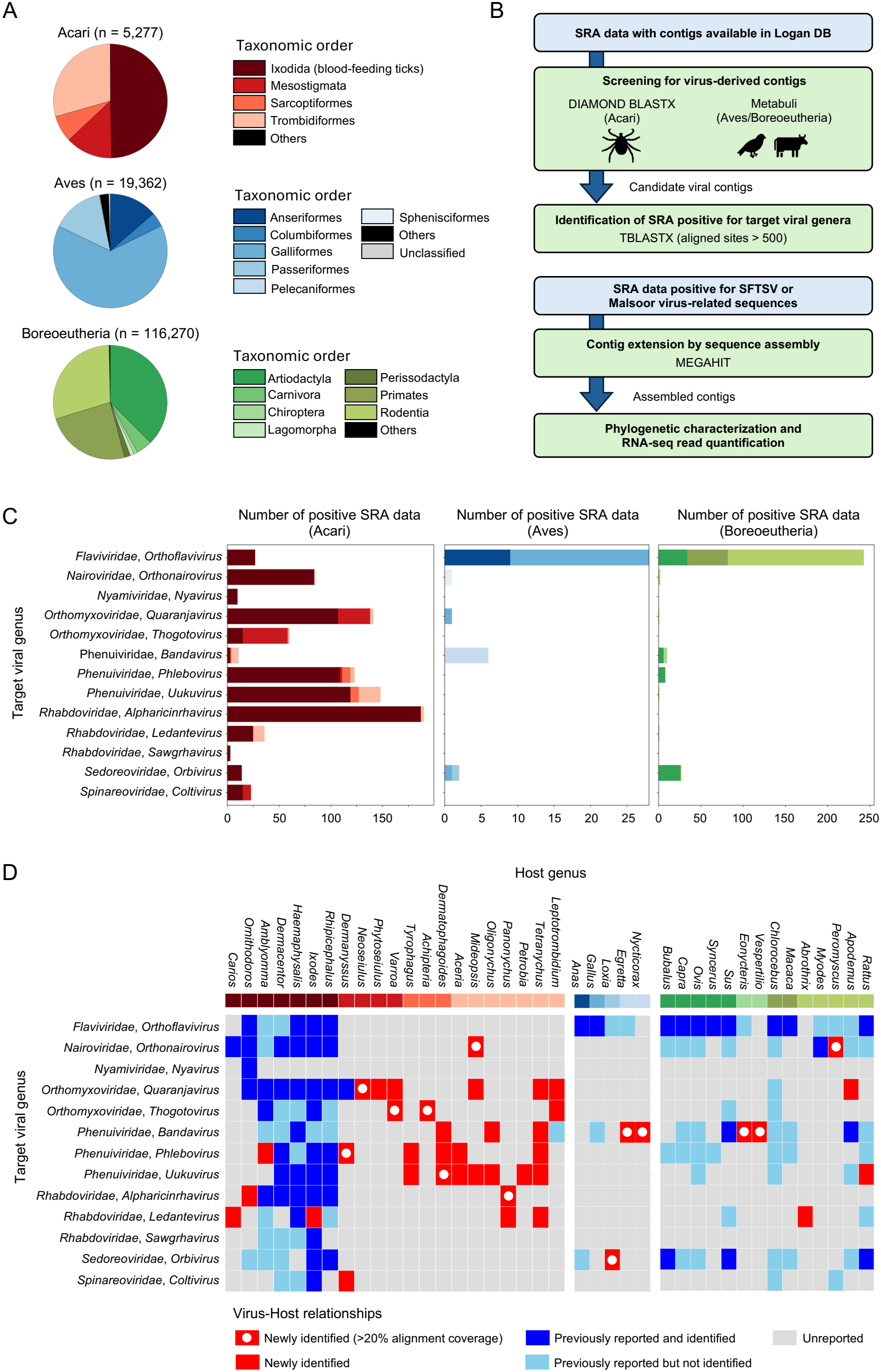
Detection of tick-borne virus (TBV)-related sequences in publicly available sequencing data. (A) Numbers and taxonomic composition of Sequence Read Archive (SRA) data analyzed in this study. Colors indicate the taxonomic orders of the source organisms. (B) Overview of the bioinformatic workflow used to identify TBV-related sequences. (C) Numbers of SRA data positive for each target viral genus in Acari, Aves, and Boreoeutheria. Colors indicate the taxonomic orders of the source organisms, as shown in (A). (D) Heatmap showing virus–host relationships at the genus level. Colors indicate whether each virus–host relationship was reported in previous studies and whether it was identified in this study. White circles indicate previously unreported virus–host relationships identified in this study with >20% alignment coverage of the reference viral genome. Alt text: (A) Pie charts show the taxonomic composition of 5,277 Acari, 19,362 Aves, and 116,270 Boreoeutheria RNA-seq data. (B) A flowchart outlines the bioinformatic workflow for identifying TBV-related sequences. (C) Horizontal bar charts show the numbers of SRA data positive for each of the 13 target viral genera across the three taxonomic groups. (D) A heatmap shows previously reported and newly identified virus–host relationships at the genus level.

### Screening for TBV-related sequences

In this study, we screened for viruses belonging to 13 TBV-related genera: *Orthoflavivirus*, *Orthonairovirus*, *Nyavirus*, *Quaranjavirus*, *Thogotovirus*, *Bandavirus*, *Phlebovirus*, *Uukuvirus*, *Alpharicinrhavirus*, *Ledantevirus*, *Sawgrhavirus*, *Orbivirus*, and *Coltivirus*.

Different methods were used to screen for viral contigs in the Acari dataset and the Aves and Boreoeutheria datasets (**Fig. 1B**). Although the number of Acari RNA-seq data was smaller than that of Aves and Boreoeutheria, the Acari data were expected to contain a greater diversity of TBVs, including potentially novel viruses. We therefore used DIAMOND BLASTX (version 2.1.8; Buchfink et al. 2021), which is computationally more demanding but allows sensitive detection of divergent viral sequences. First, Logan contigs were screened using DIAMOND BLASTX against the NCBI nonredundant protein (nr) database, with the search restricted to viral sequences (--taxonlist 10239), a minimum open reading frame (ORF) length of 50 amino acids (--min-orf 50), and a maximum E-value of 1e-4 (--evalue 1e-4). To exclude contigs showing greater similarity to non-viral sequences, a second DIAMOND BLASTX search was performed using the same parameters, except that viral sequences were excluded (--taxon-exclude 10239). Only contigs with higher bit scores against viral sequences than against non-viral sequences were retained. To further exclude potential endogenous viral sequences, the retained contigs were subjected to BLASTN searches against the NCBI core nucleotide (core_nt) database.

For the larger Aves and Boreoeutheria datasets, candidate viral contigs were identified using the classify module of Metabuli (commit: 2381a0fa; Kim and Steinegger 2024), with the refseq_prokaryote_virus database (created on April 1, 2024).

### Identification of virus-positive SRA data

To determine whether each SRA run was positive for viruses belonging to the target genera, we calculated the number of aligned sites, defined as the number of nucleotide positions in a reference viral genome covered by aligned contigs, following previous studies (Kawasaki et al. 2021; Nishimura et al. 2026). Virus-derived contigs were aligned against viral genomes in the refseq-genomic-viral database using TBLASTX (BLAST+ 2.15.0; Camacho et al. 2009), after removing redundancy at 100% nucleotide sequence identity using CD-HIT (version 4.8.1; Fu et al. 2012; W. Li and Godzik 2006). Within each SRA run, contigs were grouped by the viral genus of their top hit, defined as the hit with the highest bit score. The number of aligned sites and alignment coverage (the proportion of the reference genome covered by aligned contigs) were then calculated for each NCBI RefSeq assembly within that genus. In this study, SRA data were classified as positive for a viral genus if the number of aligned sites exceeded 500 bp for at least one of its reference genomes. Alignment coverage was visualized using viral_genome_annotator in virome_happybox (https://github.com/virus-informatics/virome_happybox) (**Fig. 2A and Supplementary Fig. 1**).

**Figure 2.**
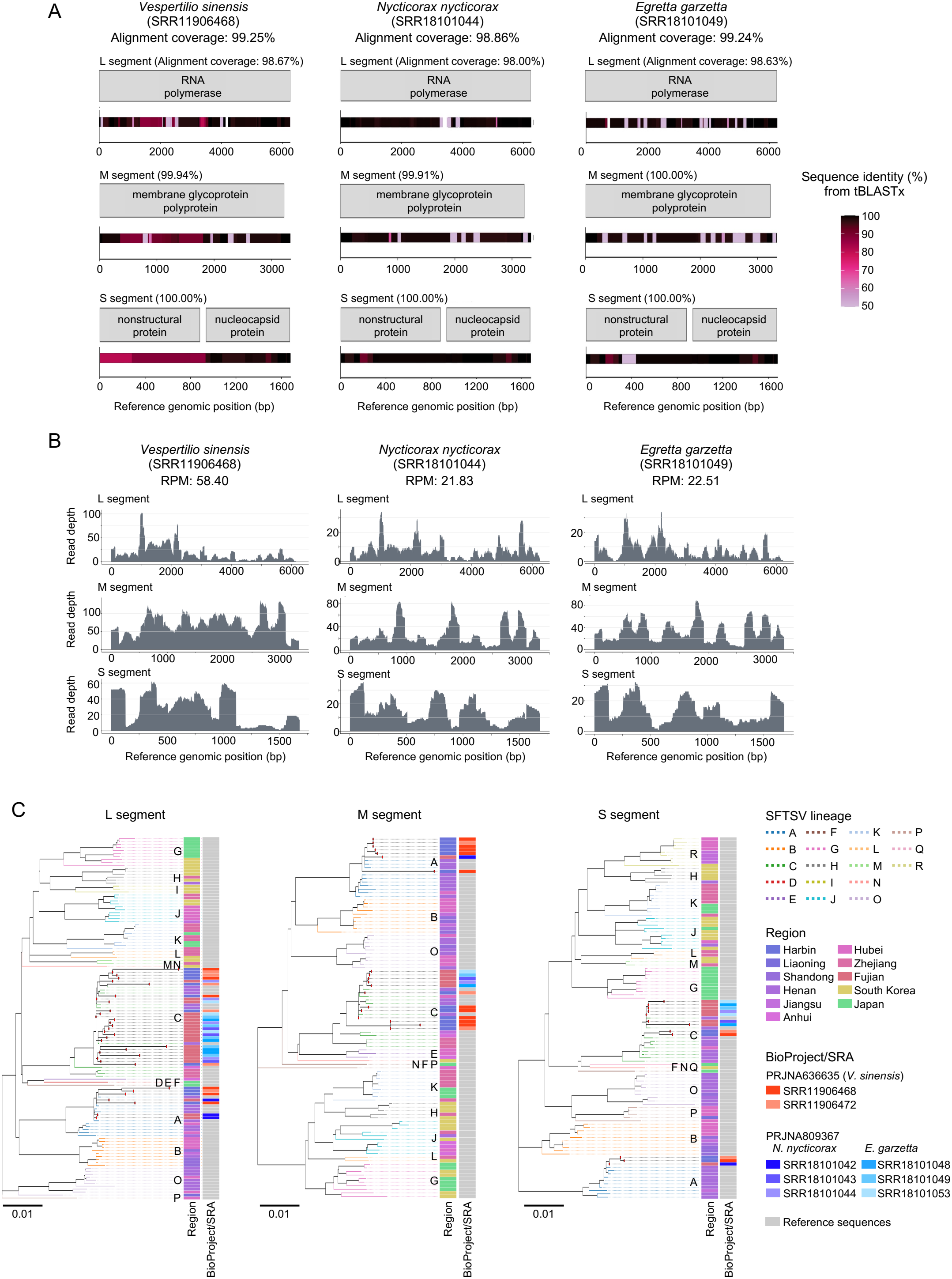
Characterization of severe fever with thrombocytopenia syndrome virus (SFTSV) identified in Asian particolored bat and heron data. (A) Sequence alignments of contigs identified in representative SRA data against SFTSV reference genomes. Colored bars indicate the genomic regions covered by the contigs, with colors indicating percentage sequence identity. (B) Read depth across the SFTSV reference genomes for the SRA data shown in (A). (C) Maximum-likelihood phylogenetic trees of SFTSV sequences for each genomic segment. Red tips indicate sequences identified in this study. Branch colors and letters indicate SFTSV lineages defined by Sang et al. (2024). Scale bars indicate the number of nucleotide substitutions per site. Alt text: (A) Sequence alignment plots show the identified sequences aligned to the L, M, and S segments of SFTSV reference genomes. (B) Read depth plots show the distribution of mapped reads across each genomic segment. (C) Three phylogenetic trees show the evolutionary relationships among SFTSV sequences for the L, M, and S segments, with annotations for viral lineages, geographic origins, and BioProject and SRA accessions.

To assess whether viral detections could be attributed to contamination associated with laboratory infections, we examined BioSample metadata and the corresponding publications. The laboratory infection cases are summarized in **Supplementary Tables 2 and 3**. The numbers of virus-positive SRA data for each target genus, including laboratory infection cases, are shown in **Fig. 1C**.

### Assessment of virus–host relationships

To determine whether the identified virus–host relationships had been previously reported, we first examined records of genus-level virus–host relationships in the Virus-Host DB (Mihara et al. 2016; https://www.genome.jp/ftp/db/virushostdb/virushostdb.tsv; downloaded on September 26, 2025) and NCBI Virus (https://www.ncbi.nlm.nih.gov/labs/virus/vssi/#/). The virus–host relationships identified after excluding viral detections potentially attributable to laboratory infections are summarized in **Fig. 1D**. References for previously reported relationships and alignment coverage for all relationships identified in this study are summarized in **Supplementary Table 4**.

### Quantification of SFTSV-derived RNA-seq reads

To quantify SFTSV-derived RNA-seq reads, raw sequencing reads were mapped to the SFTSV reference genome (NC_043450.1–NC_043452.1). Reads were first quality-filtered and adapter-trimmed using fastp (version 0.23.4; S. Chen et al. 2018), with a minimum Phred quality score of 20 (--qualified_quality_phred 20) and a minimum read length of 30 bp (--length_required 30). Adapter detection for paired-end reads was enabled (--detect_adapter_for_pe), and additional filtering and trimming options (-y -3 -x) were applied. Quality-filtered reads were mapped to the SFTSV reference genome using STAR (version 2.7.11a; Dobin et al. 2013). The STAR index was generated with --genomeSAindexNbases 3 and --genomeChrBinNbits 8. Mapping was performed with a maximum of one reported alignment per read (--outFilterMultimapNmax 1), a maximum mismatch rate of 5% (--outFilterMismatchNoverReadLmax 0.05), minimum aligned length and alignment score thresholds of 80% of the read length (--outFilterMatchNminOverLread 0.80 and --outFilterScoreMinOverLread 0.80), and a maximum intron length of 1 bp (--alignIntronMax 1). The resulting Sequence Alignment/Map files were converted to coordinate-sorted Binary Alignment/Map files and indexed using SAMtools (version 1.9; Danecek et al. 2021).

Mapped reads were counted for each viral genome segment using samtools idxstats and normalized to reads per million (RPM) based on the total number of quality-filtered reads. Coverage breadth was calculated as the percentage of reference positions covered by at least one mapped read. Per-base read depth was calculated using samtools depth -aa -d 0. Read depth across the viral genome was visualized using viral_read_quantifier in virome_happybox (https://github.com/virus-informatics/virome_happybox/tree/main/viral_read_quantifier) (**Fig. 2B and Supplementary Fig. 2)**. The metadata and alignment and read mapping statistics for the SFTSV-positive SRA data are summarized in **Supplementary Tables 5 and 6**, respectively.

### Phylogenetic analysis of SFTSV sequences

To assign the SFTSV sequences identified in this study to lineages, we performed nucleotide-based phylogenetic analyses. Reference sequences for the L, M, and S segments and their lineage designations were obtained from Sang et al. (2024). For each segment, up to 10 reference sequences per lineage were randomly selected and aligned using MAFFT (version 7.505; Katoh and Standley 2013) with the --adjustdirection option. The reference sequences used in the phylogenetic analyses are listed in **Supplementary Table 7**.

Because the SFTSV-derived contigs obtained from Logan database were fragmented, we performed *de novo* assembly to obtain longer viral genome sequences. For the SFTSV-positive SRA data, raw reads were preprocessed using fastp (-y -3 -x) and assembled *de novo* using MEGAHIT (version 1.2.9; D. Li et al. 2015, 2016) with default parameters. SFTSV-derived contigs were identified by BLASTN (BLAST+ 2.15.0; Camacho et al. 2009) searches against SFTSV reference genomes, with thresholds of ≥30% sequence identity and ≥20% query coverage.

The identified SFTSV sequences were added to the reference alignments using MAFFT with the --add and --keeplength options. The alignments were trimmed using trimAl (version 1.5.rev1; Capella-Gutiérrez et al. 2009) and deduplicated using seqkit rmdup (version 2.13.0; Shen et al. 2024). Sequences were then filtered using a custom script to remove sequences with more than three gap blocks and a gap rate of 5% or higher. Maximum-likelihood phylogenetic trees were constructed for each genomic segment using IQ-TREE (version 3.1.2; Wong et al. 2026). The resulting trees were visualized using R (version 4.5.1; R Core Team 2025) with the following packages: ape (version 5.8.1; Paradis and Schliep 2019), dplyr (version 1.2.1; Wickham et al. 2026), ggnewscale (version 0.5.2; Campitelli 2025), ggplot2 (version 4.0.3; Wickham et al. 2016), ggtree (version 4.0.5; Shuangbin Xu et al. 2022), and RColorBrewer (version 1.1.3; Neuwirth 2022). The phylogenetic trees are shown in **Fig. 2C**.

### Competitive read mapping of SFTSV lineages A and C

To quantify lineage-specific reads in the *V. sinensis* data, we performed competitive read mapping using contigs assigned to SFTSV lineages A and C by phylogenetic analyses. A STAR index was generated from a combined reference containing these contigs using the --genomeSAindexNbases 3 and --genomeChrBinNbits 8 options. Raw paired-end reads were preprocessed using fastp (version 1.4.0; S. Chen 2025) and mapped using STAR. Read pairs were assigned to the lineage with the higher sum of alignment scores from both mates. Read pairs with identical scores for both lineages or multiple equally optimal alignment positions within the assigned lineage were excluded from lineage-specific coverage analyses.

To quantify lineage-specific read depth across the SFTSV genome, we first calculated per-base read depth for each contig using SAMtools. The fragmented contigs were then aligned against the SFTSV reference genome (NC_043450.1–NC_043452.1) using BLASTN. Based on the BLASTN alignments, per-base read depth was projected onto the reference genome coordinates, accounting for nucleotide mismatches and gaps. For each lineage, when multiple contigs overlapped at the same reference genome position, the maximum read depth was retained to avoid summing read depths from overlapping contigs. Lineage-specific coverage breadth, mean read depth, and read abundance were calculated as described above. Lineage-specific read depth profiles and alignment and mapping statistics are presented in **Supplementary Fig. 3** and **Supplementary Table 8**, respectively.

### Assessment of potential contamination in SFTSV-positive data

To assess potential contamination, we compared the SFTSV sequences used in the phylogenetic analyses with publicly available sequences using BLASTN against the NCBI core nucleotide (core_nt) database. Exact matches (100% nucleotide identity and 100% query coverage) were observed for three L-segment sequences (880–1,627 bp) derived from three heron SRA data and four M-segment sequences (320–569 bp) derived from one V. sinensis SRA run. However, these exact matches were limited to partial genomic segments, and no full-length segment showed 100% nucleotide identity to previously reported sequences. These results did not support contamination from previously reported viral sequences as the sole explanation for the SFTSV detections.

To assess potential cross-contamination, we performed pairwise BLASTN comparisons of SFTSV sequences identified within the same BioProject (**Supplementary Table 9**). We identified exact matches involving S-segment contigs from three SRA runs (SRR18101044, SRR18101048, and SRR18101049) derived from *N. nycticorax* and *E. garzetta.* All SFTSV sequences detected in these runs were assigned to lineage C. The exact match between SRR18101044 and SRR18101049 spanned the entire S segment. These findings suggest possible cross-contamination among samples within the same study cohort.

### Characterization of Malsoor virus-related sequences in the *E. spelaea* data

To further characterize the *Bandavirus* sequences identified in the *E. spelaea* data, we performed BLASTN searches against the core_nt database and BLASTX searches against the clustered_nr database using NCBI BLAST (https://blast.ncbi.nlm.nih.gov/Blast.cgi). In both searches, the identified sequences showed the highest sequence similarity to Malsoor virus. Metadata for the *E. spelaea* SRA data (SRR8836182) are provided in **Supplementary Table 5**.

To investigate the phylogenetic relationships between the identified sequences and known *Bandavirus* species, we performed amino acid-based phylogenetic analyses. Raw reads were assembled *de novo* using MEGAHIT as described above. Open reading frames (ORFs) were extracted from the assembled contigs using getorf (EMBOSS version 6.6.0.0; Rice et al. 2000) with the -minsize 500 option. Reference protein sequences of RNA polymerase, membrane glycoprotein, nucleocapsid protein, and nonstructural protein of *Bandavirus* species were obtained from NCBI Virus (**Supplementary Table 10**) and aligned using MAFFT for each protein. Protein sequences were identified by BLASTP (BLAST+ 2.15.0; Camacho et al. 2009) searches against the reference sequences for each protein, with thresholds of ≥30% sequence identity and ≥20% query coverage. The identified sequences were added to the reference alignments using MAFFT with the --add and --keeplength options, trimmed using trimAl, and deduplicated using seqkit rmdup. Maximum-likelihood phylogenetic trees were constructed using IQ-TREE with the -m TEST option and 1,000 bootstrap replicates (**Fig. 3A**). No sequences from the *E. spelaea* data were included in the final phylogenetic tree for the nonstructural protein.

**Figure 3.**
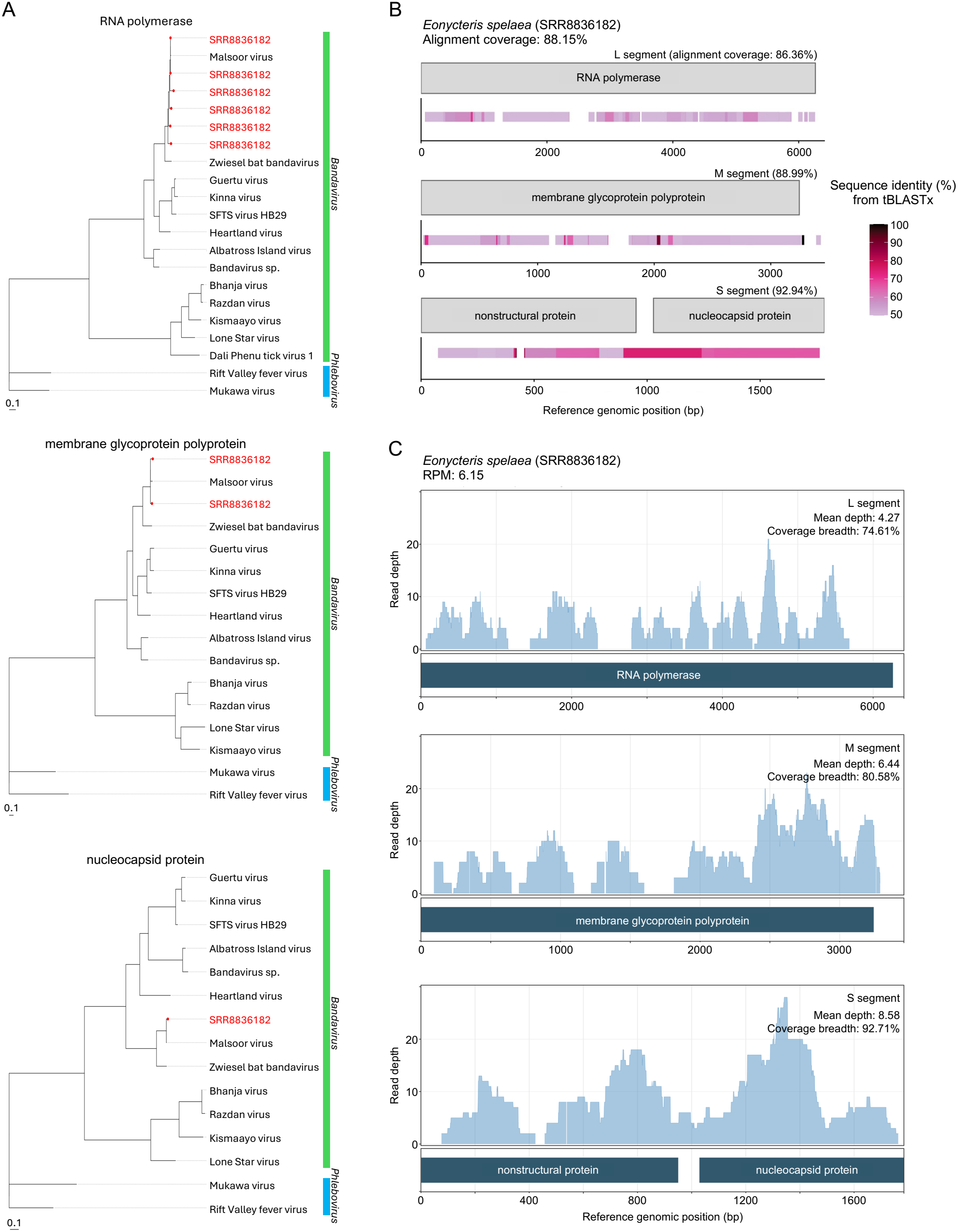
Characterization of Malsoor virus-related sequences identified in lesser dawn bat data. (A) Maximum-likelihood phylogenetic trees of protein sequences identified in lesser dawn bat data and reference sequences of *Bandavirus* species. Two *Phlebovirus* species were included as outgroups. Red tips indicate sequences identified in this study. Scale bars indicate the number of amino acid substitutions per site. (B) Sequence alignments of identified contigs against the Malsoor virus reference genome. Colored bars indicate the genomic regions covered by the contigs, with colors indicating percentage sequence identity. (C) Read depth of the identified contigs plotted at their corresponding positions in the Malsoor virus reference genome. Alt text: (A) Three phylogenetic trees show the evolutionary relationships among the RNA polymerase, membrane glycoprotein polyprotein, and nucleocapsid protein sequences. (B) Sequence alignment plots show the identified contigs aligned to the L, M, and S segments of the Malsoor virus reference genome. (C) Read depth plots show the distribution of reads mapped to the identified contigs, which are arranged according to their corresponding positions in the Malsoor virus reference genome.

To assess the extent of viral genome recovery, the identified contigs were aligned against the Malsoor virus reference genome segments (KF186497.1–KF186499.1) using TBLASTX, and alignment coverage was calculated for each segment (**Fig. 3B**).

To quantify viral RNA abundance, raw reads were mapped to the identified Malsoor virus-related contigs using STAR. To visualize read depth across the viral genome, each contig was aligned against the reference genome using BLASTN, and its per-base read depth was plotted at the corresponding reference genome positions (**Fig. 3C**).

## Results

### Detection of TBV-related sequences in publicly available RNA-seq data

We analyzed 140,909 RNA-seq data deposited in the NCBI SRA for which assembled contigs were available in Logan (Chikhi et al. 2025). These comprised 5,277 SRA data from ticks and mites (subclass Acari), 19,362 from birds (class Aves), and 116,270 from mammals (clade Boreoeutheria) (**Fig. 1A and Supplementary Table 1**). We screened for virus-derived contigs belonging to 13 genera from eight virus families that include TBVs, using DIAMOND BLASTX for Acari and Metabuli for Aves and Boreoeutheria, as described in the Methods. To minimize false-positive detections based on short sequence alignments, SRA data were classified as positive for a viral genus only if the number of aligned sites on a reference viral genome exceeded 500 bp (Kawasaki et al. 2021; Nishimura et al. 2026) (**Fig. 1B**).

Based on BioSample metadata and the original publications, we identified viral detections potentially attributable to experimental infections or the use of viral vectors. For example, 16 *Orthoflavivirus* detections in Aves and 40 *Orthoflavivirus*, 24 *Orbivirus*, and eight *Phlebovirus* detections in Boreoeutheria were potentially attributable to laboratory infection (**Supplementary Tables 2 and 3**).

The numbers of SRA data positive for each target viral genus are summarized in **Fig. 1C**. TBV-related sequences were detected in 621 SRA data from Acari (11.77%), 38 from Aves (0.20%), and 293 from Boreoeutheria (0.25%). Including detections of multiple viral genera within individual SRA runs, we obtained 1,202 genus-level viral detections: 871 in Acari, 38 in Aves, and 293 in Boreoeutheria.

Viral sequences were detected for all 13 target genera in Acari, five in Aves, and eight in Boreoeutheria. In Acari, *Alpharicinrhavirus*, *Uukuvirus*, *Quaranjavirus*, and *Phlebovirus* collectively accounted for approximately 70% of detections. More than 80% of the virus-positive Acari data were derived from blood-feeding ticks (order Ixodida). In both Aves and Boreoeutheria, *Orthoflavivirus* was the most frequently detected genus, accounting for more than 70% and 80% of detections, respectively.

### Identification of previously unreported genus-level virus–host relationships

Next, we assessed whether the genus-level virus–host relationships identified in this study had been previously reported in databases or the literature. The identified virus–host relationships and their reporting status are summarized in **Fig. 1D and Supplementary Table 4**.

Of the 42 previously unreported virus–host relationships, 13 had alignment coverage >20%. These included relationships between *Bandavirus* and four host genera (*Egretta*, *Nycticorax*, *Eonycteris*, and *Vespertilio*). Specifically, SFTSV sequences were detected in data from *Egretta*, *Nycticorax*, and *Vespertilio*, whereas Malsoor virus-related sequences were detected in data from *Eonycteris* (see below).

### Characterization of SFTSV sequences identified in heron and bat data

We first focused on the SFTSV sequences identified in data from three animal species. These sequences were detected in eight SRA data, including three from black-crowned night herons (*Nycticorax nycticorax*), three from little egrets (*Egretta garzetta*), and two from Asian particolored bats (*Vespertilio sinensis*) (**Supplementary Table 5**). The data from the two heron species belonged to the same BioProject (PRJNA809367). These data were generated from olfactory epithelium tissues collected from six individual wild birds in Xiamen, Fujian Province, China (Luo et al. 2022). The two *V. sinensis* SRA data belonged to another BioProject (PRJNA636635). These data were generated from liver and brain tissues of wild bats captured in Harbin, northeastern China (Song et al. 2020). Previous experimental infection studies in mice have demonstrated that SFTSV can replicate in the brain, liver, and spleen (R. Chen et al. 2022; Shijie Xu et al. 2021). Notably, the brain and liver, where we detected SFTSV-derived sequences in wild bats, were among the organs in which SFTSV replication had been demonstrated in mice.

To assess the extent of SFTSV genome recovery, we aligned the assembled contigs to the SFTSV reference genome. The identified contigs covered more than 90% of the SFTSV reference genome in all eight SRA runs (**Supplementary Fig. 1 and Supplementary Table 6**). In the representative data, alignment coverage was 98.86% in *N. nycticorax* (SRR18101044), 99.24% in *E. garzetta* (SRR18101049), and 99.25% in *V. sinensis* (SRR11906468), indicating near-complete genome recovery (**Fig. 2A**). Read mapping to the SFTSV reference genome further supported these detections, with viral RNA abundances of 21.83, 22.51, and 58.40 RPM in the three representative SRA runs, respectively (**Fig. 2B, Supplementary Fig. 2, and Supplementary Table 6**).

We further assessed whether the identified SFTSV sequences could be attributed to contamination from other studies or cross-contamination among samples within the same study. To evaluate the former possibility, we systematically compared these sequences with publicly available SFTSV sequences. Although some sequences were identical to previously reported sequences, none of the full-length genomic segments showed 100% sequence identity to previously reported sequences.

Therefore, contamination from previously reported viral sequences was unlikely to account for all of the SFTSV sequences detected in this study. We then assessed potential cross-contamination by comparing SFTSV sequences identified within the same BioProject. Identical S-segment sequences were identified in three heron SRA runs, including an exact match spanning the entire S segment between SRR18101044 and SRR18101049 (**Supplementary Table 9**). Although cross-contamination among these heron samples could not be ruled out, the overall sequence evidence was consistent with SFTSV infection in herons and bats.

### Phylogenetic characterization of SFTSV sequences

We next sought to determine the phylogenetic lineages of the SFTSV sequences identified in this study. For this purpose, we performed phylogenetic analyses of the L, M, and S segments using the reference nucleotide sequences reported by Sang et al. (2024). All SFTSV sequences detected in this study were assigned to either lineage A or C (**Fig. 2C**), both of which are among the major SFTSV lineages previously reported in China (Sang et al. 2024). The known geographic distributions of these lineages were also broadly consistent with the sampling locations in this study (Harbin and Xiamen).

Interestingly, both lineages A and C were detected in each of the two BioProjects. Most of the heron data yielded lineage C sequences, whereas all sequences from one adult *N. nycticorax* (SRR18101042) belonged to lineage A. In contrast, both lineages were detected within each of the two

*V. sinensis* SRA runs (SRR11906468 and SRR11906472). To further characterize the co-detection of lineages A and C in the *V. sinensis* data, we quantified lineage-specific reads based on their alignment scores against contigs assigned to each lineage. Across the three genome segments in the two *V. sinensis* SRA runs, mapping coverage breadth ranged from 42.43% to 69.90% for lineage A and from 75.59% to 100% for lineage C (**Supplementary Fig. 3 and Supplementary Table 8**). These results suggest that the co-detection of lineages A and C in the *V. sinensis* data may reflect genuine co-infection rather than merely artifacts of sequence assembly (**see Discussion**).

### Detection of Malsoor virus-related sequences in *E. spelaea*

We also identified a previously unreported association between *E. spelaea* and the genus *Bandavirus* (**Fig. 1D**). We performed BLASTN searches against the core_nt database and BLASTX searches against the clustered_nr database. Both searches identified Malsoor virus as the closest match, with maximum nucleotide and amino acid sequence identities of 83.88% and 99.50%, respectively. In the phylogenetic analyses, all sequences identified in the *E. spelaea* data clustered with Malsoor virus reference sequences (**Fig. 3A**).

The International Committee on Taxonomy of Viruses (ICTV) uses an amino acid sequence identity below 95% in the L protein to demarcate species within the genus *Bandavirus*. In this study, the identified sequences were fragmented, and we could not reconstruct the full-length L protein sequence. However, five of the seven recovered L protein fragments shared more than 95% amino acid sequence identity with the corresponding regions of the Malsoor virus L protein. Together, these findings suggest that the identified sequences may derive from Malsoor virus, although this identification remains tentative.

The identified contigs covered 88.15% of the Malsoor virus reference genome, with mean amino acid sequence identities of approximately 50–60% (**Fig. 3B**). Read mapping to the identified contigs further supported their presence, with a mapping coverage breadth of 79.15% across the Malsoor virus reference genome and a viral RNA abundance of 6.15 RPM (**Fig. 3C**).

Malsoor virus is closely related to SFTSV and Heartland virus and was originally isolated from combined liver and spleen homogenates of *Rousettus leschenaultii* in India (Mourya et al. 2014). The *E. spelaea* data analyzed here was generated from a spleen sample collected from a wild individual captured in Singapore (**Supplementary Table 5**) (Chionh et al. 2019). This finding may provide additional information on the host range and geographic distribution of Malsoor virus and related viruses.

## Discussion

In this study, we screened more than 140,000 publicly available RNA-seq data derived from Acari, Aves, and Boreoeutheria, resulting in 1,202 genus-level detections of TBV-related sequences (**Fig. 1**). Notably, we identified four previously unreported genus-level virus–host relationships involving *Bandavirus* (**Figs. 2 and 3**). These findings demonstrate that publicly available RNA-seq data, even those not originally generated for virus discovery, can provide additional information on the host ranges and geographic distributions of TBVs. Our study highlights the potential of large-scale reanalysis of publicly available RNA-seq data as a complementary approach to TBV surveillance.

This study identified SFTSV genomic sequences in RNA-seq data derived from two heron species (*N. nycticorax* and *E. garzetta*) and one bat species (*V. sinensis*) (**Fig. 2**). Although previous studies have reported evidence of SFTSV infection in birds and bats based on the detection of viral RNA or antibodies (A.-L. Xu et al. 2024; Z. Li et al. 2016; Byun et al. 2025), to our knowledge, SFTSV infection has not previously been reported in these three species. As suggested in previous studies, animal movements may contribute to the geographic spread of SFTSV (Yun et al. 2015; Sheng et al. 2025; Ji et al. 2024). Notably, migratory movements have been documented in both *N. nycticorax* and *E. garzetta* (Ledwoń and Betleja 2015; Pang et al. 2023), and seasonal migration has also been reported in *V. sinensis* (Kamiyama and Kawai 2025). These findings highlight the need to investigate the potential roles of these animal species in the geographic spread of SFTSV.

Interestingly, we detected both SFTSV lineages A and C in each of the two *V. sinensis* SRA runs (**Fig. 2C**). Reassortment between SFTSV lineages has been repeatedly reported (Lee et al. 2023; Z. Li et al. 2017; Wen et al. 2024), suggesting that co-infection with distinct lineages can occur under natural conditions. However, apparent co-detection of distinct lineages could also result from sequence assembly artifacts or contamination with viral sequences from other samples. Our lineage-specific read mapping analysis suggested that the observed co-detection was unlikely to result solely from sequence assembly artifacts (**Supplementary Fig. 3 and Supplementary Table 8**). Furthermore, comparisons of the identified sequences with publicly available SFTSV sequences and among samples within the same BioProject did not support contamination as the sole explanation for the observed co-detection (**Supplementary Table 9**). Together, these findings suggest that the co-detection of SFTSV lineages A and C in the *V. sinensis* data may reflect natural co-infection, although further investigation is needed.

Virus surveillance through reanalysis of publicly available sequencing data has several inherent limitations. First, the original experimental procedures, from sample collection to sequencing, are difficult to verify retrospectively. This limits our ability to determine whether the detected viral sequences originated from the corresponding host species or from contamination. Assessing the origin of detected viral sequences also depends on the completeness and accuracy of the metadata provided by the original submitters. Second, differences in sequencing methods and data quality among studies may affect viral detection sensitivity. Finally, samples are collected for different research purposes, which can introduce sampling bias. Consequently, publicly available data may not always be representative of the species or geographic regions examined.

Despite these limitations, our study demonstrates the utility of large-scale reanalysis of publicly available RNA-seq data for identifying previously unrecognized virus–host relationships. Although this approach cannot provide definitive evidence of infection, it can help identify potential infections that warrant further investigation. Together, our findings highlight the potential of publicly available RNA-seq data to complement conventional field-based virus surveillance.

## Author Contributions

Project design, management, and supervision: Junna Kawasaki and Tadaki Suzuki

Bioinformatics analyses: Takeru Tsunoi and Junna Kawasaki

Data visualization and figure preparation: Takeru Tsunoi and Junna Kawasaki

Support for bioinformatics analyses: Takeshi Arashiro, Sho Miyamoto, Takashi Kondo, and Jumpei Ito

Manuscript drafting: Takeru Tsunoi and Junna Kawasaki

Manuscript editing: Junna Kawasaki, Takeru Tsunoi, and Tadaki Suzuki

All authors reviewed and approved the final manuscript.

## Acknowledgements

We thank Dr. Daisuke Kobayashi for his constructive feedback on this research. Supercomputing resources were provided by the Human Genome Center (The University of Tokyo). We thank Youworks Inc. for their technical support in the development and implementation of the virome_happybox software package (https://github.com/virus-informatics/virome_happybox). The authors used ChatGPT Classic and Google Gemini 3.5 to assist with code development and language revision of the manuscript. We would like to thank Editage (https://www.editage.jp/) for English language editing. Some of the icons used in the figures were obtained from BioArt (https://bioart.niaid.nih.gov/).

## Data availability

The SFTSV sequences and Malsoor virus-related sequences identified in this study have been deposited in Zenodo (https://doi.org/10.5281/zenodo.24552535).

## Figure legends

**Supplementary Figure 1.**
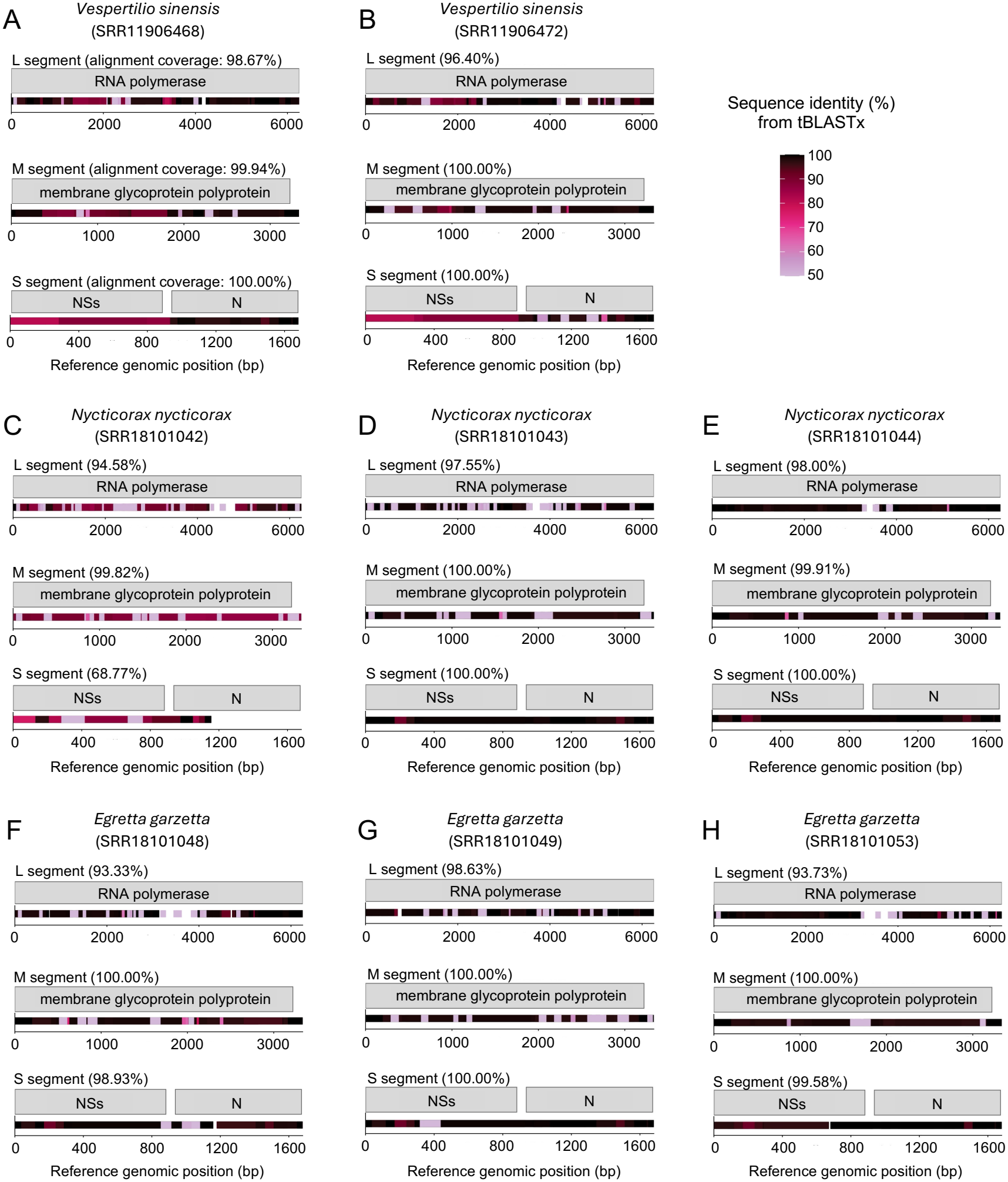
Alignment of assembled SFTSV contigs to reference genomes. Panels A–B: *V. sinensis*; C–E: *N. nycticorax*; F–H: *E. garzetta*. Horizontal axes indicate nucleotide positions within each segment, and gray boxes indicate protein-coding regions. Colored bars represent aligned sequences, with colors indicating percentage sequence identity (pident). Percentages indicate alignment coverage for each segment. Alt text: Figures showing viral contig alignments against reference genome segments of SFTSV. Panels A–B represent *Vespertilio sinensis* data, C–E represent *Nycticorax nycticorax* data, and F–H represent *Egretta garzetta* data. Each panel displays the L, M, and S genome segments, with gray boxes indicating protein-coding regions and colored bars indicating aligned viral sequences. Color intensity represents amino acid sequence identity, and percentages indicate alignment coverage.

**Supplementary Figure 2.**
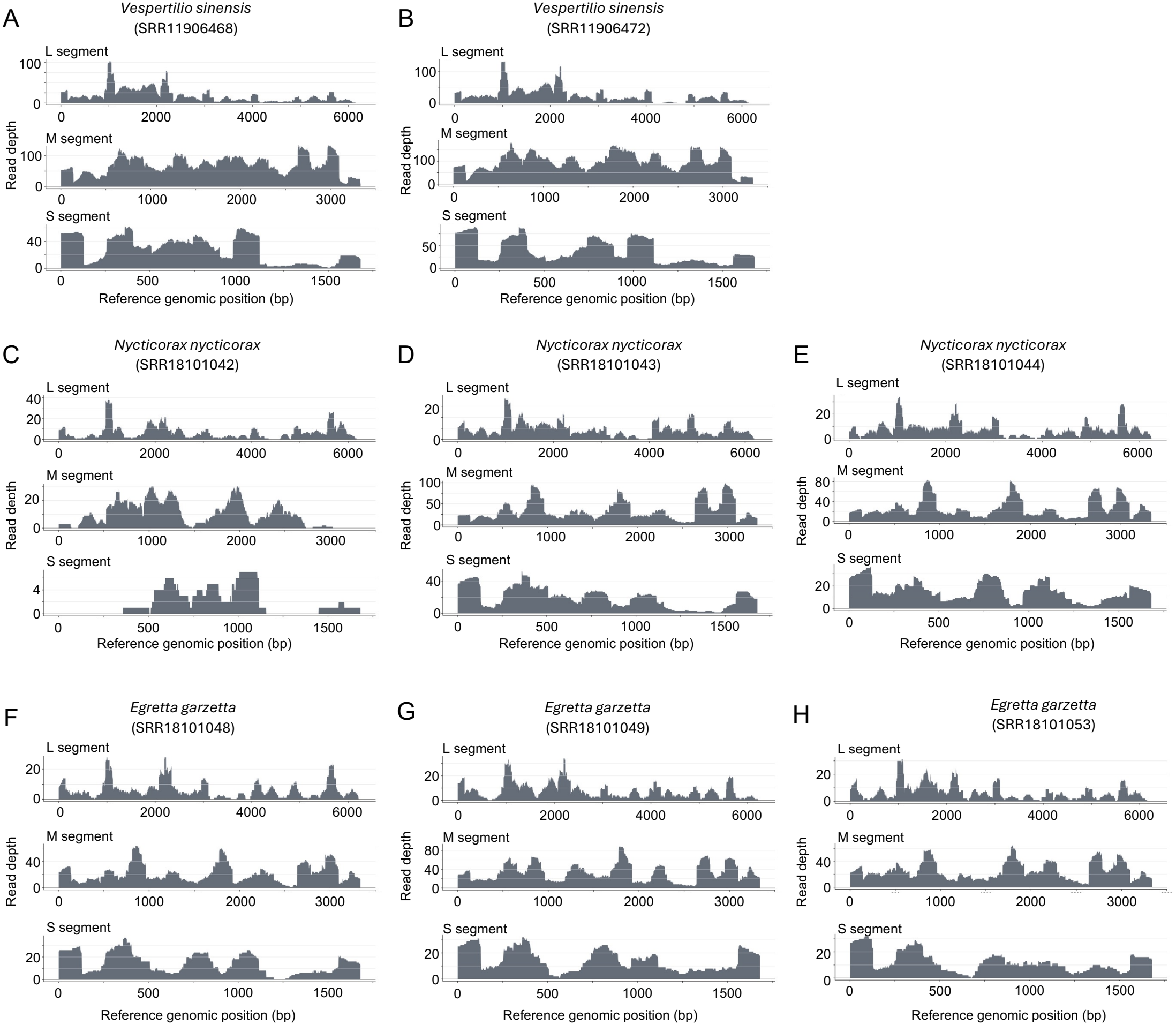
SFTSV read depth across reference genome segments. Panels A–B: *V. sinensis*; C–E: *N. nycticorax*; F–H: *E. garzetta*. Read depth is shown across the L, M, and S segments of the SFTSV reference genome. Alt text: Figures showing sequencing read distributions across the L, M, and S segments of the SFTSV reference genome. Panels A–B represent *Vespertilio sinensis* data, C–E represent *Nycticorax nycticorax* data, and F–H represent *Egretta garzetta* data. In each panel, gray area plots indicate read depth along the nucleotide positions of each genome segment.

**Supplementary Figure 3.**
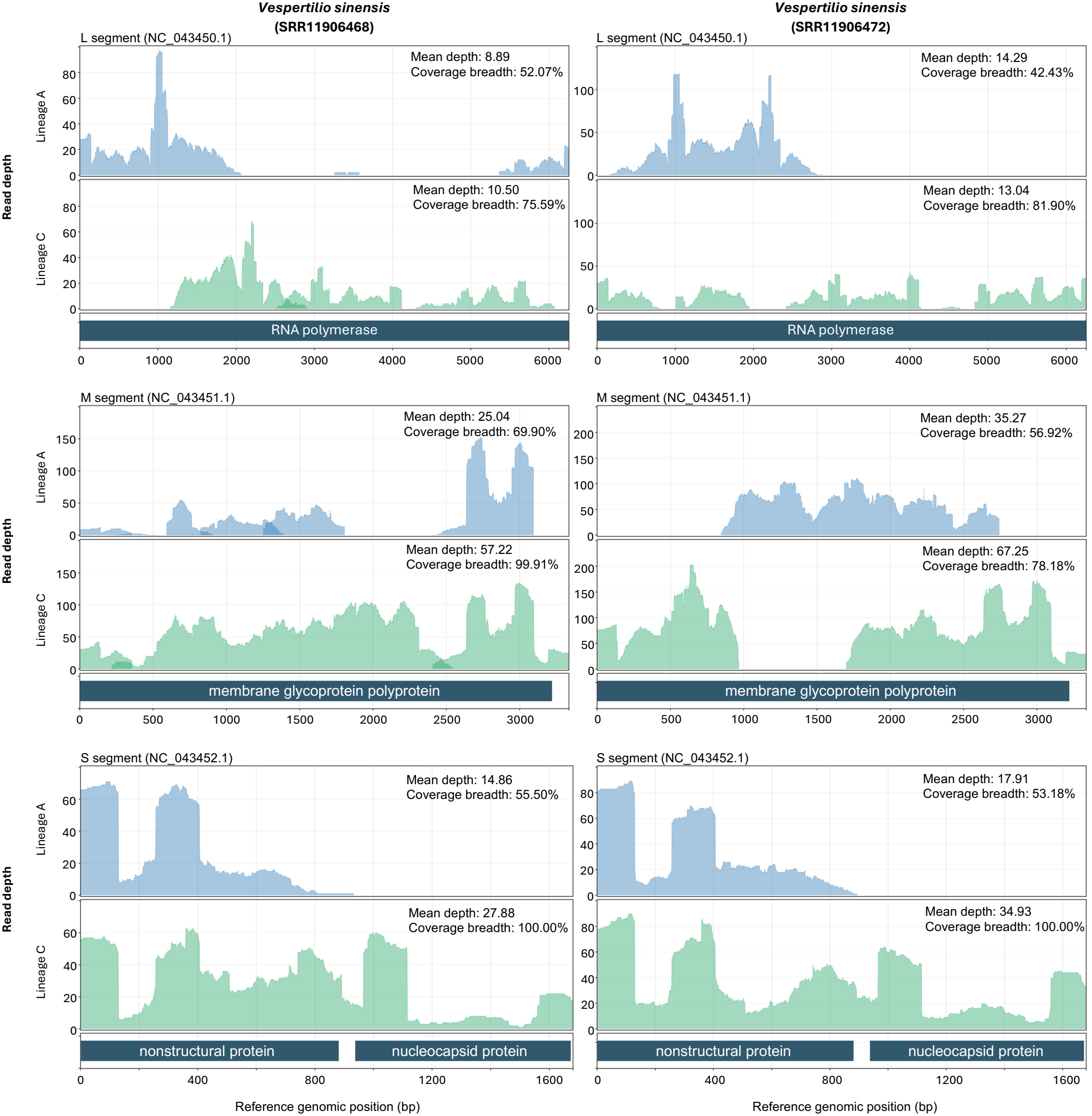
Lineage-specific read depth for SFTSV lineages A and C detected in *V. sinensis* data. Lineage-specific read depth was calculated by competitive read mapping against contigs assigned to lineages A and C and plotted at the corresponding positions in the SFTSV reference genome. Blue and green areas indicate read depth for lineages A and C, respectively. Alt text: Lineage-specific read depth plots show the distribution of reads assigned to SFTSV lineages A and C across the L, M, and S genome segments in two *Vespertilio sinensis* SRA runs (SRR11906468 and SRR11906472). Lineage A is shown in blue and lineage C in green.

## Supplementary data

Supplementary Table 1. Number of SRA data screened for TBV-related genera.

Supplementary Table 2. Number of virus-positive SRA data for each virus genus.

Supplementary Table 3. List of virus-positive cases identified as laboratory infections.

Supplementary Table 4. Summary of previously reported and newly identified virus–host relationships.

Supplementary Table 5. Metadata for samples in which SFTSV and Malsoor virus-related sequences were detected.

Supplementary Table 6. Statistical outcomes of alignment/mapping to SFTSV reference genomes.

Supplementary Table 7. List of SFTSV reference sequences used in phylogenetic analysis.

Supplementary Table 8. Lineage-specific alignment and read mapping statistics for SFTSV sequences.

Supplementary Table 9. Pairwise nucleotide sequence identity of SFTSV sequences detected in different samples within the same BioProject.

Supplementary Table 10. List of *Bandavirus* protein reference sequences used in phylogenetic analysis of Malsoor virus-related sequences.

